# Regulatory INDEL Prioritization in SNV-Dominated Immune-Associated GWAS Loci

**DOI:** 10.64898/2026.12.12.773111

**Authors:** Vayun Chugh, Di Huang, Ivan Ovcharenko

## Abstract

Interpreting noncoding variation connects disease associations to regulatory mechanisms. Analyses focused on single-nucleotide variants (SNVs) can result in linked insertions and deletions (INDELs) being unaccounted for. We compared shift-aware TREDNetV2 training strategies and jointly scored SNVs and INDELs at genome-wide association study (GWAS) loci. Among 6,472 immune-associated GWAS lead INDELs with all proxies in strong linkage disequilibrium scored, 400 uniquely met a pooled predicted-effect threshold. In 374 blocks, the INDEL passed while all linked SNV proxies fell short. Prioritization increased with INDEL length, although 78.3% altered five or fewer bases. Across three K562-trained enhancer models, top-ranked INDELs showed higher enrichment estimates for immune and blood-cancer GWAS associations than top-ranked SNVs. Prioritized INDELs and SNVs highlighted shared immune programs; top-ranked INDELs showed greater FOXO3 and FUS binding disruptions than SNVs. Across 4,542 INDELs measured by a massively parallel reporter assay in K562-active elements, regulatory-impact predictions matched measured effects (*P* < 10^−72^). Under shift augmentation, direction concordance rose from 53.9% overall to 76.8% in the top 5% by absolute predicted effect. In particular, predictions recovered the disruptive direction of a causal GATA2 enhancer deletion. These findings support joint SNV–INDEL scoring to prioritize regulatory candidates for functional follow-up.

## 1 Introduction

Genome-wide association studies (GWAS) identify loci linked to complex traits and diseases, but linkage disequilibrium (LD) often leaves several correlated variants with similar association evidence. Most trait-associated variants lie in noncoding regions, where their effects on gene regulation require functional interpretation [1, 2]. Analyses centered on single-nucleotide variants (SNVs) can omit linked insertions and deletions (INDELs) from this evaluation [3, 4]. INDELs alter one or more bases and can disrupt transcription factor binding sites or change the spacing of cis-regulatory motifs. Accounting for these regulatory effects expands the set of candidate variants available for interpreting a disease association. The practical question is which linked variant has the strongest functional evidence, particularly when statistical associations provide similar support for several candidates in a regulatory region.

Population-scale studies have cataloged millions of common INDELs, including variants in strong LD with reported GWAS associations [3]. Their regulatory contribution is supported by expression quantitative trait locus (eQTL) mapping: including imputed INDELs increased mapping power by 9.9% and identified INDEL-specific associations for 325 genes [5]. In immune-mediated diseases, fine-mapping of disease-colocalizing regulatory QTLs produced smaller credible sets enriched for putatively causal INDELs [6]. The relative contribution of each variant class also depends on the loci and traits examined. A joint analysis of SNVs and INDELs identified INDELs as the highest-posterior-probability causal candidates at 7 of 89 associated loci, although their overall credible-set enrichment was nonsignificant [4]. The inclusion of INDELs allows the reported association marker and the candidate regulatory perturbation to be assessed separately, with functional evidence guiding the choice of alleles for experimental investigation.

Functional measurements and sequence-based predictions have been widely used to evaluate the regulatory effects of noncoding variants. Massively parallel reporter assays (MPRAs) measure allelic regulatory effects at scale and can reveal multiple functional variants within the same association signal [7, 8]. Sequence models, including Basset, DeepSEA, TREDNet, Enformer, and Borzoi, predict regulatory activity from DNA sequence [9–13]. Differences between allele-specific outputs provide a common scoring definition for SNVs and INDELs. Applying these scores within LD blocks asks whether a candidate INDEL has a stronger predicted regulatory effect than its linked alternatives.

Computational scoring of INDELs requires attention to allele representation. Cropping or padding a length-changing allele to a fixed input window shifts otherwise unchanged flanking sequence and can alter model predictions. Korsakova et al. demonstrated these positional effects and evaluated alignment-aware averaging and output stitching to reduce technical variation [14]. For locus-level prioritization, the relevant criterion is agreement with regulatory effects and preservation of useful variant rankings. We therefore evaluated positional sensitivity alongside experimental effects and disease enrichment when choosing a model for downstream analysis.

Here, we evaluated joint SNV–INDEL functional prioritization at immune-associated GWAS loci using TREDNetV2, a K562 implementation of the two-phase TREDNet framework [11, 15]. We compared a centered-input retrain, shift augmentation, and consistency regularization using enhancer classification and MPRA measurements. Applying these models to immune-associated lead INDELs and their LD proxies identified candidate regulatory INDELs for functional follow-up. The LD-block-level analysis assessed which lead INDELs uniquely met a pooled predicted-effect threshold, how prioritization varied with edit length, and which regulatory programs were associated with the selected candidates. Lead-only SNVs selected using the same eligibility criteria and score threshold provided a reference for functional annotation.

## 2 Results

### 2.1 A TREDNetV2-based framework for evaluating INDEL effects

We first established a workflow for joint SNV–INDEL scoring and prioritization at immune-associated GWAS loci (Figure 1). The framework combines a fixed Phase I sequence encoder with a Phase II K562 enhancer classifier [11, 15]. We identified open chromatin regions using DNase-seq and retained those overlapping H3K27ac signals as positive training examples [15]. We compared centered-input retraining, shift augmentation, and consistency regularization, then used allele-specific predictions to evaluate INDELs alongside linked SNVs.

**Figure 1.**
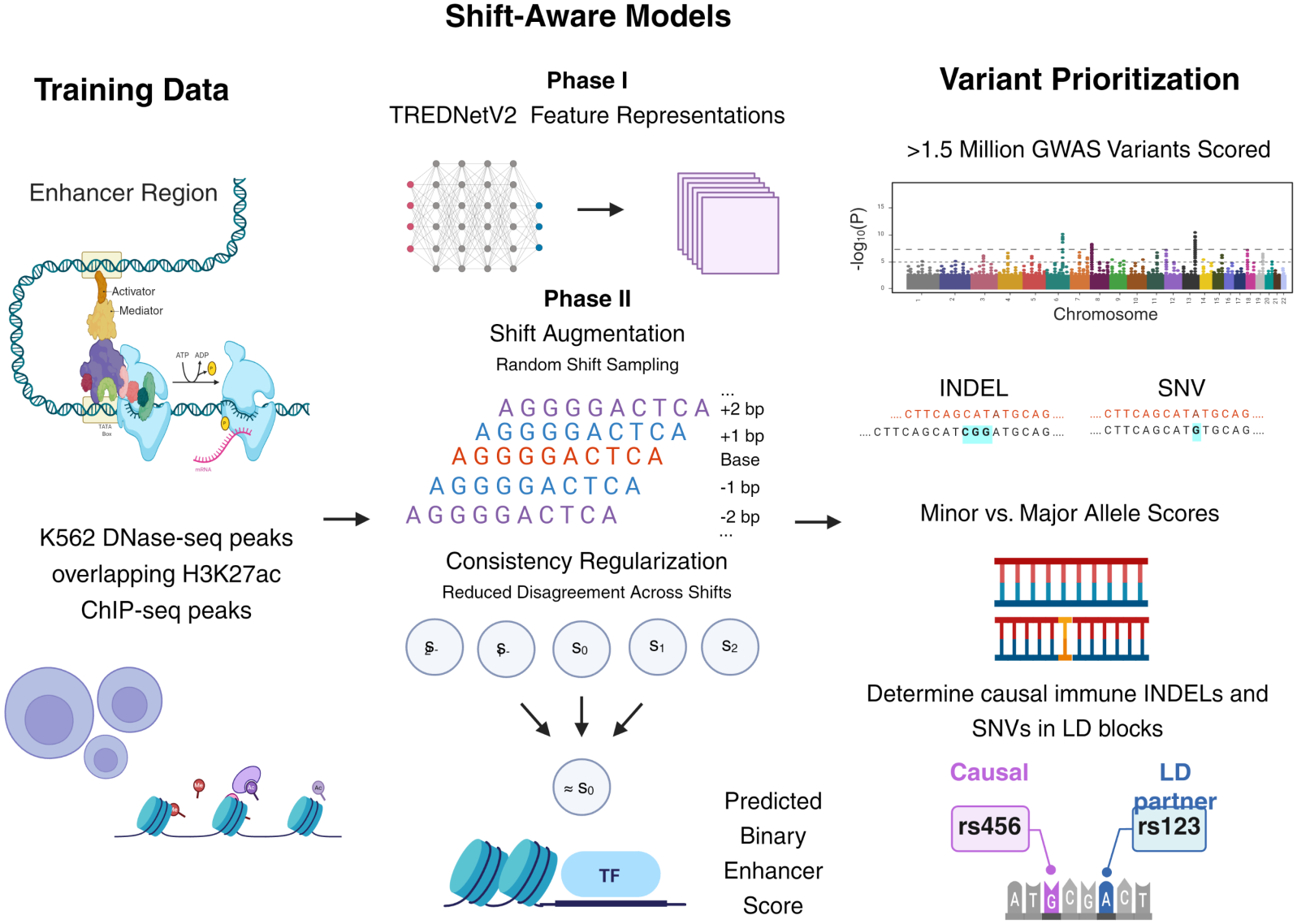
Overview of joint SNV–INDEL scoring and functional prioritization at immune-associated GWAS loci. Positive training regions were K562 DNase-seq peaks overlapping H3K27ac ChIP-seq peaks [15]. The K562 enhancer classifier was trained using the TREDNetV2 retrain, shift augmentation, or consistency regularization. The resulting models were then used for genome-wide allele scoring and prioritization of candidate regulatory INDELs relative to LD proxies in immune-associated LD blocks. Created with BioRender [16].

We evaluated model behavior before comparing SNVs and INDELs within disease-associated loci. To quantify positional sensitivity, we scored 4,342 held-out regions at their centered position and after every integer displacement from *−*10 to +10 bp. Because the nucleotide sequence itself was unchanged, any difference in enhancer probability resulted solely from its position within the 2,001-bp input window (Figure 2a). Identical sequences showed measurable prediction changes, and a subset crossed the fixed classification threshold (Figure 2b–c). Detailed shift-dependent statistics are provided in Supplementary Figure S1.

**Figure 2.**
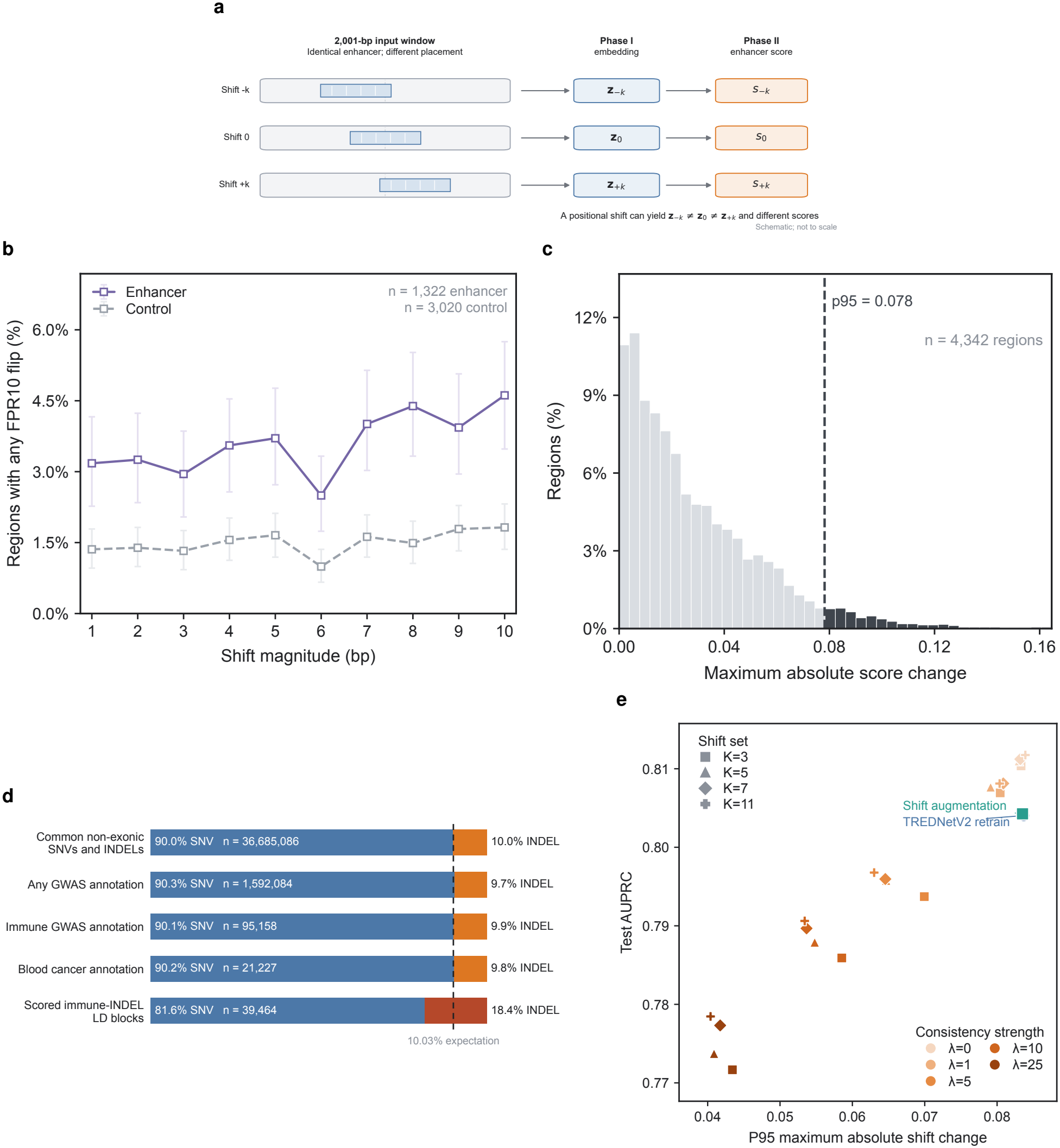
Fixed-window placement introduces technical variation in an SNV-dominated variant-prioritization setting. **a)** Moving an unchanged enhancer within the 2,001-bp input window changes its alignment relative to model operations and can alter its enhancer probability. **b)** Percentage of enhancers and controls crossing the frozen FPR10 threshold under at least one shift. Error bars denote 95% region-bootstrap intervals. **c)** Per-region maximum absolute enhancer-probability change across 20 nonzero shifts. The dashed line marks the 95th percentile, 0.078. Panels b and c contain 1,322 positive enhancers and 3,020 controls. **d)** SNV and INDEL composition across successive analysis stages. The dashed line marks the 10.03% INDEL share among common non-exonic variants. The final row summarizes 39,464 variant occurrences across 6,472 eligible immune-associated LD blocks with a lead INDEL. **e)** Test AUPRC versus the 95th percentile of per-region maximum absolute enhancer-probability change for 22 Phase II training strategies. Lower horizontal-axis values indicate greater positional stability.

This issue is particularly relevant when INDELs are ranked against linked SNVs. INDELs represented 10.03% of common non-exonic variants and approximately 10% of GWAS-annotated variants, but the candidate variants surrounding them were predominantly SNVs (Figure 2d). Among immune-associated LD blocks with an INDEL lead, 81.6% of evaluated variants were SNVs. These blocks included predictions for the recorded lead and every resolved proxy in strong LD (*r*^2^ *>* 0.8). Positional sensitivity during INDEL allele construction could therefore influence whether an INDEL is ranked above or below linked SNVs, directly affecting functional prioritization within an association locus.

We compared centered-input retraining (the TREDNetV2 retrain), shift augmentation, and consistency regularization across shifted representations. Greater positional stability could accompany reduced enhancer discrimination (Figure 2e). We therefore evaluated the principal models against experimental allelic effects and disease-ranking benchmarks to select one for locus-level analysis. Detailed training comparisons are provided in Supplementary Figure S1 and Table S1.

### 2.2 Predicted INDEL effects correlate with MPRA measurements

To assess whether predicted effects could prioritize functional INDELs, we compared model predictions with experimentally measured allelic effects from the K562 MPRA of Siraj et al. [8]. The benchmark comprised all 4,542 INDELs with finite allelic-effect estimates in regulatory elements classified as active in K562 by the source study, including 1,429 expression-modulating variants (emVars). Of 22,951 INDELs in the source table, 22,829 had finite K562 estimates before the activity filter was applied (Methods). All three models showed positive associations between left/right-averaged predicted effects and measured log_2_Skew (Figure 3b–d). Pearson correlations were 0.277, 0.277, and 0.264 for the TREDNetV2 retrain, shift augmentation, and consistency model (*K* = 5 shifted representations, with consistency penalty weight *λ* = 1), respectively (all *P <* 10*^−^*^72^). Corresponding Spearman correlations were 0.156, 0.157, and 0.152, indicating modest agreement with experimental effects.

**Figure 3.**
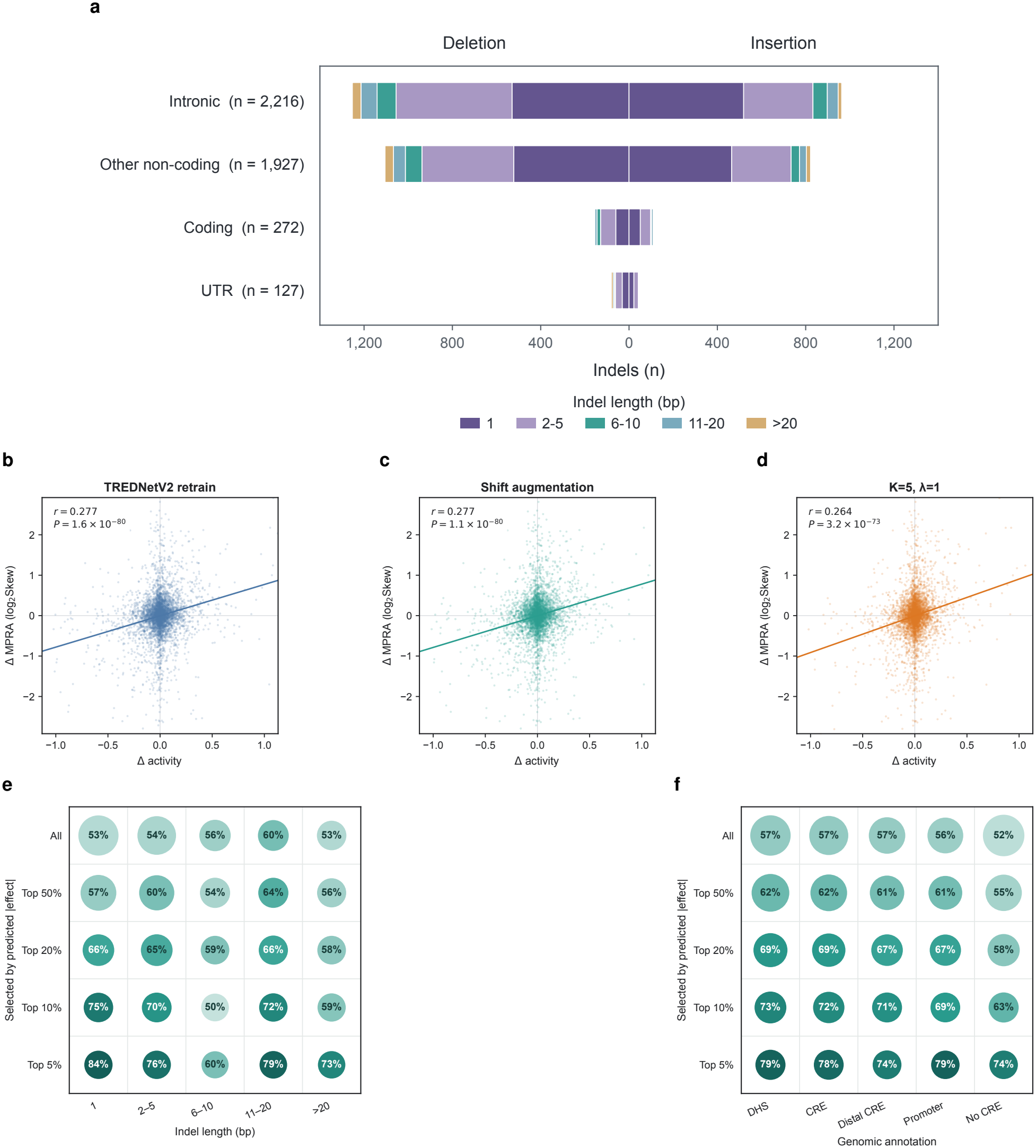
K562 MPRA benchmarks of INDELs. **a)** Joint distribution of the 4,542 active INDELs by genomic consequence, edit type, and length. Rows are ordered by decreasing count. Deletion counts extend left and insertion counts right. Colors indicate length bins, and row labels give totals. Consequence classes are mutually exclusive, with coding, UTR, intronic, then other noncoding precedence. **b–d)** Predicted ALT-minus-REF logit effects versus measured MPRA log_2_Skew for the TREDNetV2 retrain, shift augmentation, and consistency models. Predictions are averaged across left/right alignments. Each plot shows the same 4,542 active INDELs, with least-squares fit lines. **e–f)** Shift-augmentation direction concordance among variants ranked by predicted effect magnitude, stratified by INDEL length (e) or genomic annotation (f). Rows show nested fractions selected by the global ranking. Circle color and labels indicate concordance, and size indicates subgroup sample count.

The benchmark spanned 2,597 deletions and 1,945 insertions and was predominantly noncoding (94.0%), with intronic and other noncoding variants forming the largest groups (Figure 3a). Most INDELs (85.7%) altered five or fewer bases. Positive correlations were observed across all five length bins (Table 1). For shift augmentation, the strongest Pearson and Spearman correlations occurred in the 11–20-bp group (*r* = 0.402, *ρ* = 0.314; *N* = 232), with fewer observations supporting the longer bins.

**Table 1:** K562 MPRA INDEL correlations by inserted or deleted length. Each model entry reports Pearson *r* / Spearman *ρ* for the same variants in the indicated length bin, using left/right-averaged predictions.

| Indel length | *N* | Shift augmentation | TREDNetV2 retrain | Consistency (*K* = 5, *λ* = 1) |
|---|---|---|---|---|
| 1 bp | 2,200 | 0.242 / 0.118 | 0.242 / 0.117 | 0.228 / 0.117 |
| 2–5 bp | 1,691 | 0.270 / 0.172 | 0.268 / 0.172 | 0.255 / 0.163 |
| 6–10 bp | 289 | 0.394 / 0.144 | 0.394 / 0.145 | 0.412 / 0.144 |
| 11–20 bp | 232 | 0.402 / 0.314 | 0.400 / 0.308 | 0.354 / 0.290 |
| > 20 bp | 130 | 0.171 / 0.181 | 0.175 / 0.186 | 0.159 / 0.166 |

Ranking all 4,542 benchmark INDELs by absolute predicted effect under shift augmentation yielded progressively higher direction concordance in nested subsets selected from this global ranking: 53.9% across all variants, 58.3% in variants with prediction scores in the top 50%, 64.6% in the top 20%, 68.4% in the top 10%, and 76.8% in the top 5%. The top-5% subset contained 228 INDELs, of which 175 had concordant predicted and measured directions (95% Wilson interval, 70.9 to 81.8%). This prioritization also selected variants with larger experimental effects: mean absolute log_2_Skew increased from 0.360 overall to 0.826 in the top 5%, while the fraction of variants classified as emVars increased from 31.5% to 64.0%.

The improvement from the full set to the top-5% subset was observed within each length bin and each genomic annotation group (Figure 3e–f). Among the top-ranked variants, direction concordance was 79.2% for DHS-overlapping INDELs, 77.9% for CRE-overlapping INDELs, and 74.3% for those outside annotated CREs. These subgroup estimates describe overlapping genomic categories and increasingly small ranked subsets.

In a complementary saturation-mutagenesis benchmark, consistency regularization increased direction concordance for 1-bp deletions to 79.90%, compared with 76.29% for the TREDNetV2 retrain and 75.77% for shift augmentation (exact McNemar *P* = 0.016 and *P* = 0.008, respectively), without improving correlations with measured effects. The K562 SuRE SNV benchmark served as a negative control because SNVs preserve sequence length. Similar correlations and direction concordance across the three principal models indicated that the shift-aware strategies largely preserved SNV effect prediction. Detailed results are provided in Supplementary Figures S2 and S3 and Supplementary Tables S2, S3, and S4.

### 2.3 Predictions recover experimentally characterized regulatory INDEL effects

We assessed two experimentally characterized regulatory INDELs to evaluate the scoring framework. We first selected rs143702418, a 3-bp insertion in an intronic regulatory element of SMIM1, from the preceding K562 MPRA benchmark [8]. Previous work identified this insertion as a regulator of SMIM1 and Vel blood group antigen expression. Reporter constructs testing the insertion on both backgrounds of the linked SNV rs1175550 showed reduced activity in K562 and HEL cells, supporting an independent regulatory effect of the insertion. The K562 reporter comparison gave *P* = 0.000683. Electrophoretic mobility-shift assays also demonstrated allele-dependent protein binding, although the responsible protein was not identified [17].

The shift augmentation model assigned rs143702418 a predicted Δ_mean_ of *−*0.441 (*P* = 0.0341), matching the experimentally established reduction in SMIM1 regulatory activity. A matched 3-bp insertion, rs3084408, with a small measured MPRA effect had a predicted Δ_mean_ of *−*0.105 (*P* = 0.2817). In the K562 benchmark, the measured MPRA allelic effects (Δ MPRA, reported as log_2_ Skew) were *−*0.384 and +0.022, respectively [8] (Figure 4a).

**Figure 4.**
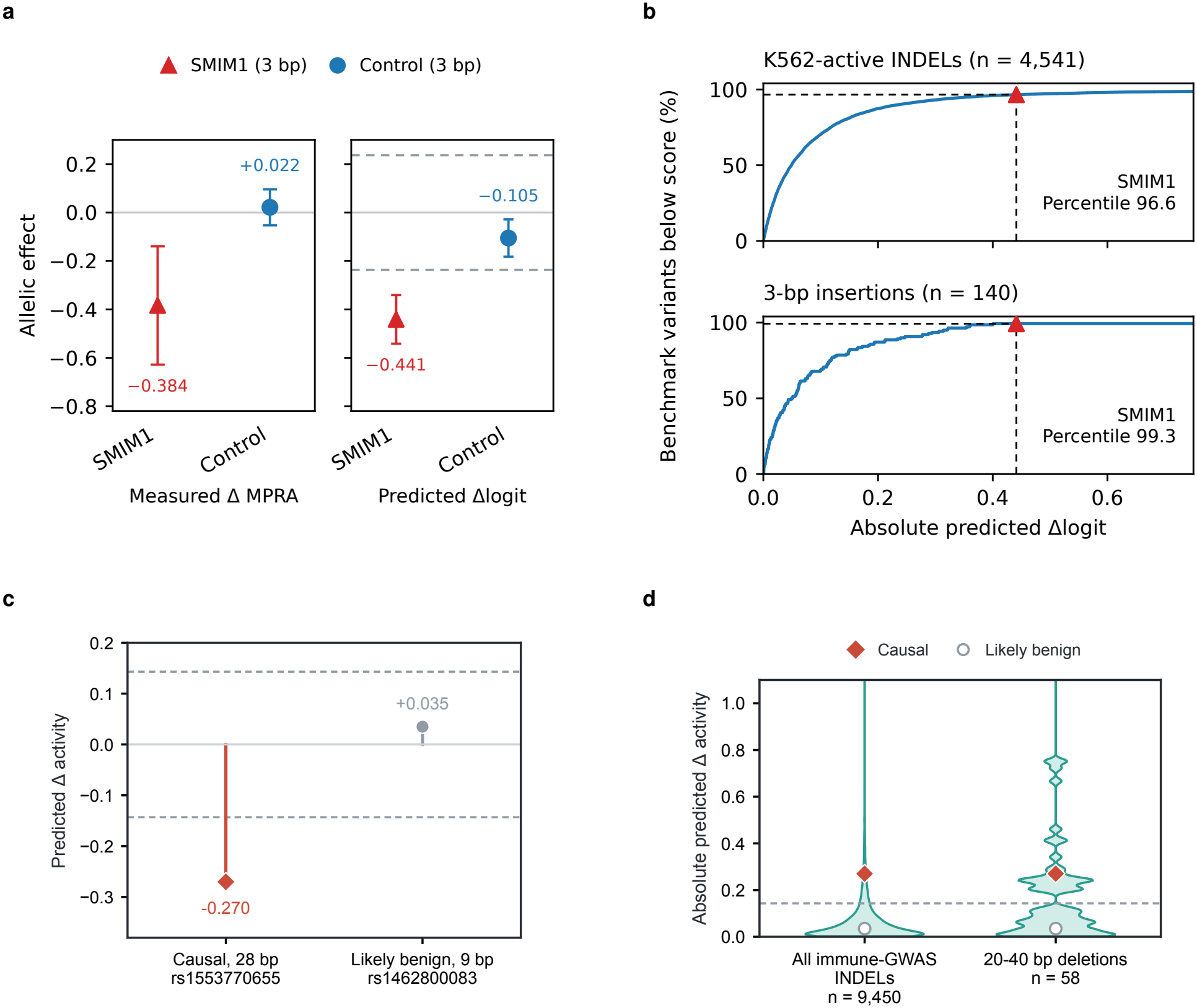
Predicted and experimentally measured regulatory INDEL effects at SMIM1 and GATA2. **a)** Measured MPRA effects and shift augmentation predictions for the SMIM1 3-bp insertion rs143702418 (red triangles) and matched 3-bp comparator rs3084408 (blue circles). Δ MPRA is the log_2_ ratio of normalized ALT to REF reporter activity. MPRA bars show approximate 90% confidence intervals. Model bars span predictions from two sequence alignments. Dashed lines mark the top-10% absolute predicted-effect cutoff among K562-active benchmark INDELs (0.236). **b)** Cumulative distributions of absolute predicted effects for all other K562-active benchmark INDELs and other 3-bp insertions. Triangles and dashed guides mark the SMIM1 score and percentile. **c)** Predicted effects for the causal GATA2 28-bp deletion rs1553770655 and nearby likely benign 9-bp deletion rs1462800083. **d)** Absolute predicted-effect distributions for immune-associated INDELs and 20–40-bp deletions. Red diamonds mark the causal deletion. Open gray circles mark the comparator. Dashed lines in c–d mark the immune-associated INDEL top-10% cutoff (0.143). Displays in b and d are limited to absolute effects of 0.75 and 1.10, respectively. Counts and percentiles use complete distributions.

The SMIM1 insertion exceeded the empirical predicted-effect-magnitude cutoff of 0.236 and ranked at the 96.6th percentile among the 4,541 other K562-active benchmark INDELs. To account for insertion length, we also compared it with the 140 other 3-bp insertions. It ranked at the 99.3rd percentile within this length-matched set (*P* = 0.00714; Figure 4b). Thus, the model recovered the experimentally supported direction of the SMIM1 regulatory effect and prioritized the insertion relative to variants of the same type and length.

For the second case, we examined rs1553770655 [18], a heterozygous germline 28-bp deletion identified in a patient with MonoMAC syndrome. It lies in the conserved intronic GATA2 +9.5 enhancer, which is occupied by GATA2 and TAL1 and maintains GATA2 expression in hematopoietic stem and progenitor cells. The deletion removes the CATCTG E-box and a nearby imperfect GATA motif (GATAG), and shortens the eight-base spacer between the E-box and the AGATAA motif by five bases [19]. Reduced GATA2 transcription in patient cells and reduced reporter activity support its causal role in GATA2 haploinsufficiency [19, 20]. Deletion of the orthologous enhancer in mice also depleted hematopoietic stem and progenitor cells and impaired vascular integrity [19].

The shift augmentation model assigned rs1553770655 a predicted Δ_mean_ of *−*0.270 (*P* = 0.0384), matching the experimentally established loss of enhancer function. A nearby 9-bp deletion classified as likely benign in ClinVar had a predicted Δ_mean_ of +0.035 (*P* = 0.4917) [21]. The causal deletion exceeded the empirical predicted-effect-magnitude cutoff of 0.143 and ranked at the 96th percentile among 9,450 immune-associated INDELs. Because a 28-bp deletion might have a large predicted-effect magnitude simply by altering more sequence, we also compared it with 58 immune-associated deletions between 20 and 40 bp. It ranked at the 83rd percentile within this length-matched set (Figure 4c–d). Thus, the model assigned a strong negative predicted allelic effect to a known causal regulatory variant, and its magnitude was not explained solely by deletion length.

### 2.4 High-scoring INDELs are enriched for disease associations and regulatory annotations

To assess the relevance of predicted-effect rankings to disease associations, we compared the three principal training strategies across 3,092,084 common non-exonic variants, including all 1,592,084 GWAS-annotated variants and 1,500,000 sampled non-GWAS variants (Methods). Because non-GWAS variants were sampled, we weighted them to recover their representation in the full universe of 36.7 million variants.

Within each model and variant class, variants were ranked by predicted-effect magnitude, *|*Δ_logit_*|*, and disease enrichment was evaluated in the top 10%. All three models ranked immune- and blood-cancer-associated INDELs near the top of their distributions, but the shift augmentation model produced the largest enrichment estimates (Figure 5a).

**Figure 5.**
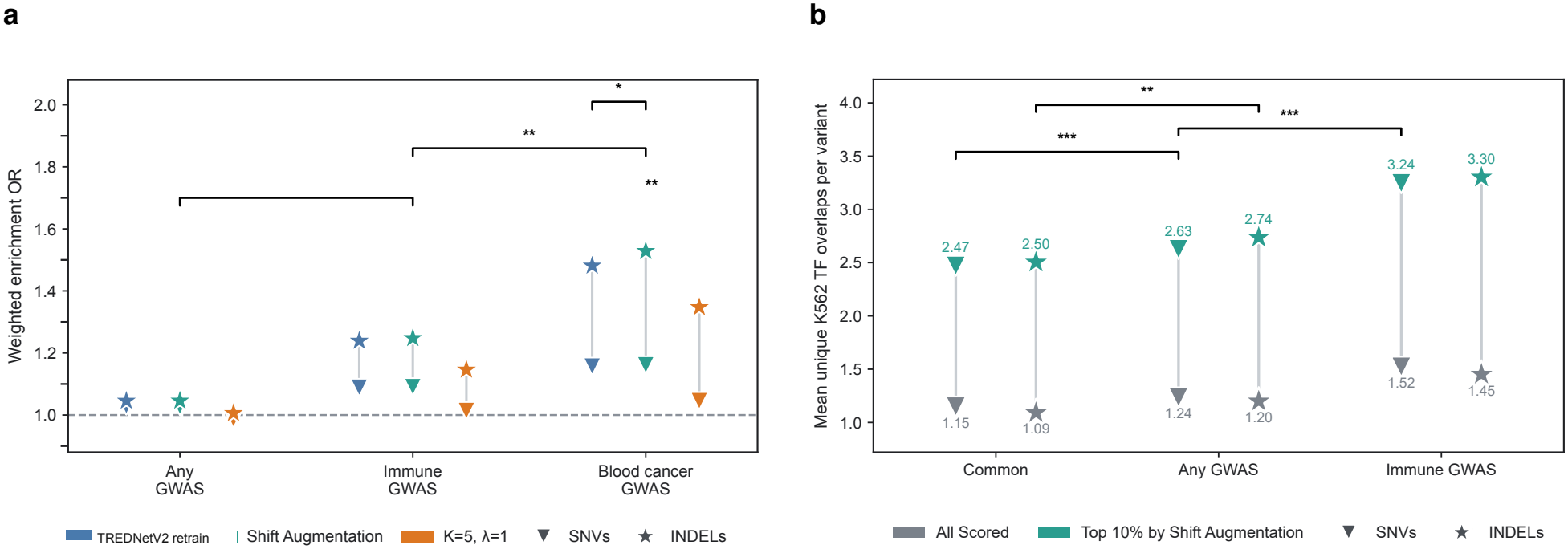
Genome-wide disease enrichment and regulatory annotation of variants with large predicted-effect magnitudes. **a)** Inverse-probability-weighted enrichment of Any-GWAS, immune-associated, and blood-cancer-GWAS annotations among the top 10% of SNVs and INDELs ranked by *|*Δ_logit_*|*. Colors indicate model and symbols indicate variant class. Brackets denote prespecified paired comparisons between GWAS categories or between Shift augmentation and the TREDNetV2 retrain. Significance was assessed using chromosome-stratified 5-Mb block bootstrap tests with Benjamini–Hochberg correction. **b)** Mean number of unique K562 ReMap transcription factor overlaps per variant in the full sets and the top 10% ranked within each displayed category and variant class by the shift augmentation model. Variants with no TF overlap were included, and TF identities were counted once per variant. Plotted brackets compare top-ranked GWAS variants with top-ranked non-GWAS common variants, or top-ranked immune-associated variants with top-ranked non-immune GWAS variants. These two-sided Welch tests were corrected by Benjamini–Hochberg across eight adjacent-category comparisons, including the corresponding full-set comparisons. The text reports a separate family of six tests comparing the top 10% with the remaining 90% (Methods). * *q <* 0.05, ** *q <* 0.01, *** *q <* 0.001.

The advantage of shift augmentation over the TREDNetV2 retrain was modest but detectable for blood-cancer INDELs. Relative to the TREDNetV2 retrain, the shift augmentation model increased enrichment by Δ log_2_(OR) = 0.045 (95% CI, 0.005–0.084; *P* = 0.028; BH-adjusted *q* = 0.049). Because the TREDNetV2 retrain controls for retraining without exposure to displaced inputs, this comparison indicates that the shift augmentation model modestly improved disease-relevant INDEL ranking. High-scoring INDELs showed larger enrichment estimates for immune- and blood-cancer-associated variants than SNVs.

Variants in the top 10% by predicted effect magnitude under the shift augmentation model overlapped binding regions for more distinct K562 transcription factors (TFs) per variant, on average, than the remaining 90%. We identified TF overlaps using ReMap2022 [22]. Across all scored variants, mean TF counts in the top 10% versus the remaining 90% were 2.47 versus 1.00 for SNVs (*P* = 2.49 *×* 10*^−^*^801^, *q* = 1.49 *×* 10*^−^*^800^) and 2.50 versus 0.93 for INDELs (*P* = 2.68 *×* 10*^−^*^280^, *q* = 5.36 *×* 10*^−^*^280^), using two-sided Welch t-tests with Benjamini–Hochberg adjustment. Pooling SNVs and INDELs, the top 10% averaged 2.5 TFs per variant. The full set, which includes the top 10%, averaged 1.1 (Figure 5b). Among immune-associated variants, mean TF counts for the top 10% versus the remaining 90% were 3.24 versus 1.33 for SNVs (*P* = 3.57 *×* 10*^−^*^36^, *q* = 4.28 *×* 10*^−^*^36^) and 3.30 versus 1.25 for INDELs (*P* = 1.28 *×* 10*^−^*^7^, *q* = 1.28 *×* 10*^−^*^7^).

Shift augmentation produced the largest immune and blood-cancer INDEL enrichment estimates while preserving enhancer classification and MPRA agreement. We therefore selected it for subsequent TF-overlap, LD-block, and candidate-prioritization analyses.

### 2.5 Top-ranked INDELs are associated with distinct TF binding patterns

Using the shift augmentation model, we compared ReMap2022 K562 TF-peak overlap near immune-associated variants in the top 10% of each predicted-effect-magnitude distribution [22]. This set contained 1,144 INDELs and 9,160 SNVs.

We retained TFs with an odds ratio of at least 2.0 in at least one variant class and applied FDR and genomic-support filters to remove sparse or unstable estimates. Relative preference was then defined by the ratio

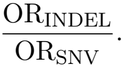

TFs with ratios of at least 1.5 were classified as INDEL-biased. Ratios greater than 0.67 and less than 1.5 were classified as shared, whereas ratios of 0.67 or lower were classified as SNV-biased. These labels describe relative enrichment between variant classes. Of the 248 retained TFs, 153 were shared, 56 were INDEL-biased, and 39 were SNV-biased (Figure 6).

**Figure 6.**
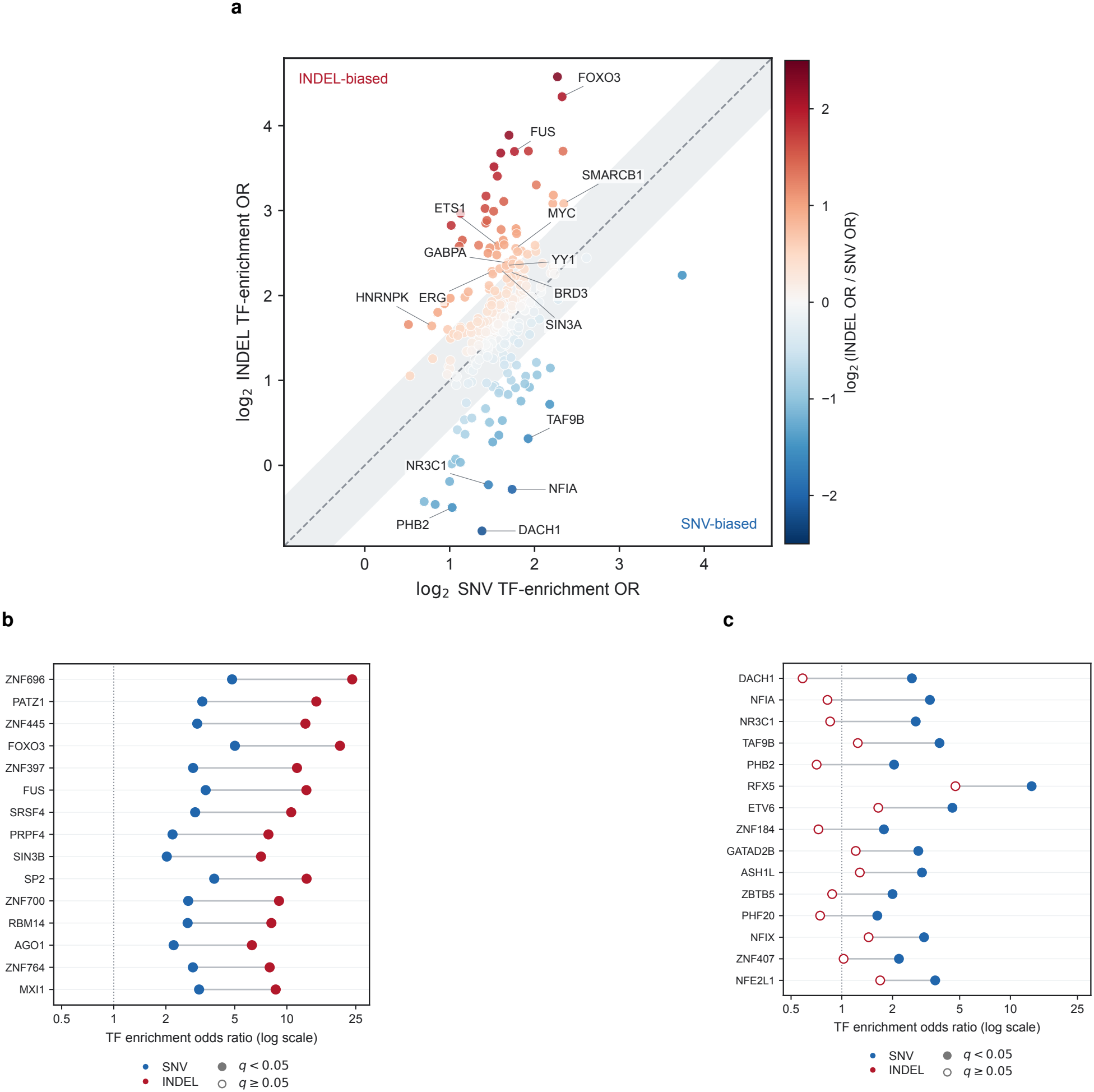
Top-ranked immune INDELs show selective K562 transcription factor overlap patterns. **a)** K562 TF-overlap enrichment among the top 10% of immune-associated INDELs and SNVs by predicted-effect magnitude under Shift augmentation. Of 248 retained TFs, 56 were INDEL-biased, 153 shared, and 39 SNV-biased using OR_INDEL_*/*OR_SNV_ cutoffs of *≥* 1.5, *>* 0.67 to *<* 1.5, and *≤* 0.67, respectively. **b)** The 15 strongest INDEL-biased TFs. **c)** The 15 strongest SNV-biased TFs. Endpoints show class-specific odds ratios. Filled points denote *q <* 0.05 after correction.

FOXO3 and FUS were strongly INDEL-biased. FOXO3 enrichment was greater among INDELs than SNVs (OR = 20.27 versus 5.01), as was FUS enrichment (OR = 12.96 versus 3.40). Both class-specific associations remained significant after multiple-testing correction (*q <* 0.001). ERG and other hematopoietic regulators fell into the shared or INDEL-biased categories. DACH1 showed the opposite pattern, with enrichment among SNVs but not INDELs (OR = 2.60 versus 0.59).

### 2.6 Functional prioritization of INDELs within immune-associated LD blocks

We compared recorded immune-associated lead INDELs with all resolved and scored LD proxies using the selected shift augmentation model. The analysis covered 6,472 INDEL-led blocks defined by *r*^2^ *>* 0.8 (Methods). Sampling-weighted SNV and INDEL predicted-effect distributions were pooled to define a common top-10% threshold, *T*_pool_ = 0.1483. For each variant *j*, the threshold ratio was

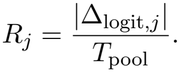

We called a block a *lead-only block* when *R*_lead_ *≥* 1 and *R <* 1 for every LD proxy. Under this rule, we identified 400 lead-only INDEL-led blocks, representing 6.18% of the analyzed blocks. These blocks contained 726 immune-associated variants (412 INDELs and 314 SNVs). In other loci, no threshold ratio exceeded one, an LD proxy was favored, or more than one candidate had *R ≥* 1 (Figure 7). The observed 400-block count fell within the block-composition null distribution (Supplementary Figure S4).

**Figure 7.**
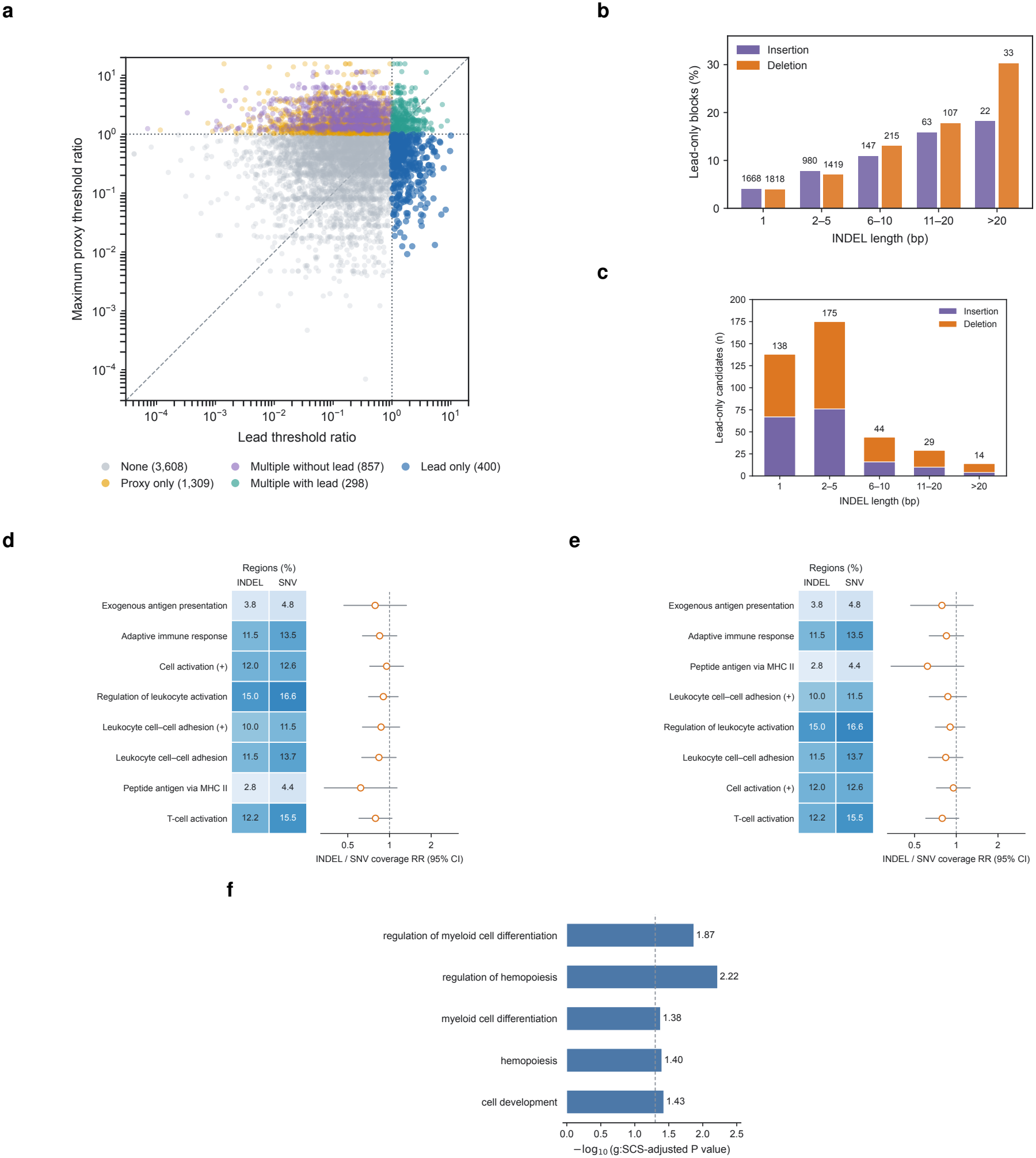
Within-locus INDEL prioritization and immune regulatory programs. **a)** Lead and strongest-proxy threshold ratios in 6,472 eligible immune-associated INDEL-led blocks (*r*^2^ *>* 0.8). Dashed lines mark the pooled top-10% threshold. Colors distinguish five block classes, including 400 lead-only blocks. **b)** Percentage of eligible blocks in which only the lead INDEL exceeds the pooled threshold, by edit type and length. Bars show observed rates. Numbers give eligible block counts. **c)** Composition of the 400 lead-only candidates. Of these, 313 are at most 5 bp. **d and e)** Independently ranked leading GREAT GO Biological Process terms for 400 lead-only INDELs and 3,130 lead-only SNVs selected using the same eligibility criteria. Both panels display the same eight terms. Tiles show region coverage. Points show INDEL-to-SNV coverage risk ratios with 95% confidence intervals. Direct comparisons are nonsignificant after Benjamini–Hochberg correction across 5,424 terms. Dashed lines mark RR = 1. **f)** g:Profiler enrichment of 99 unique K562 ReMap transcription factors overlapping 13 of the 50 INDELs with greatest lead–proxy separation, against the 399 TFs observed across eligible immune-associated leads. Bars show *−* log_10_ g:SCS-adjusted *P* values. The dashed line marks adjusted *P* = 0.05.

For the symmetric comparison used in the functional-annotation analysis, the same eligibility criteria and lead-only rule were applied to 52,074 SNV-led blocks, yielding 3,130 lead-only SNVs (6.01%) (Supplementary Table S5). The adjusted INDEL-versus-SNV odds ratio for lead-only status was 1.003 (95% CI, 0.900 to 1.118; *P* = 0.958). This comparison places the selected INDELs alongside an equivalently ascertained SNV cohort for functional interpretation, consistent with the absence of significant INDEL enrichment in genetic credible sets reported by Gagliano et al. [4].

Most of these comparisons placed a lead INDEL against LD proxies that were SNVs. The 400 lead-only blocks contained 1,105 LD proxies, of which 1,077 were SNVs (97.5%). In 374 blocks, or 93.5% of the lead-only blocks, every LD proxy was an SNV. The remaining 26 blocks contained another INDEL. These 374 lead INDELs would be absent from an SNV-only functional-scoring workflow (Supplementary Table S6).

We next measured how far each prioritized lead INDEL stood above its strongest LD proxy. Lead–proxy separation was defined as

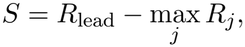

where *j* indexes all LD proxies. Median threshold ratios were 1.505 for leads and 0.389 for their strongest proxies. Median lead–proxy separation was 1.140.

Lead-only rates rose from about 4% for 1-bp edits to 16–18% for 11–20-bp edits. The *>* 20-bp bin was smaller and less precise. Each unit increase in log(1 + length) was associated with greater odds of lead-only status (adjusted OR 2.25, 95% CI 1.94 to 2.61), whereas insertion versus deletion had no independent association (OR 1.005, *P* = 0.965). Nevertheless, 313 of the 400 lead-only candidates (78.3%) were at most 5 bp (Figure 7).

We analyzed the functions of 400 lead-only INDELs and 3,130 lead-only SNVs using GREAT with basal-plus-extension regulatory domains [23, 24]. Both cohorts were selected using the same eligibility criteria and pooled threshold. As expected, these immune-associated variants were associated with immune-related processes, including exogenous antigen presentation, adaptive immune response, T-cell activation, and leukocyte activation and adhesion (Figure 7d and e). None differed significantly in direct INDEL–SNV region coverage. The smallest unadjusted *P* value among them was 0.102. Thus, the prioritized INDELs occupy many of the same immune regulatory contexts as prioritized SNVs, rather than defining a separate class-wide program. A matched gene-context GO sensitivity analysis likewise did not identify a robust between-class term difference (Supplementary Results).

We next asked whether the 50 lead INDELs with the greatest lead–proxy separation converged on a more specific regulatory program. Thirteen INDELs overlapped K562 ReMap peaks, yielding 99 unique TFs. Enrichment was tested against a common background of 399 TFs observed across the eligible immune-associated LD-block leads in the same K562 ReMap annotation [22, 25]. Five GO terms passed g:SCS correction: regulation of myeloid cell differentiation, regulation of hemopoiesis, myeloid cell differentiation, hemopoiesis, and cell development (Figure 7f). Among the 50 most strongly separated SNVs, 24 overlapped ReMap TF peaks, but their TF set yielded no corrected GO Biological Process term under the same background. This difference in within-set enrichment did not translate to a significant direct TF-term difference between variant classes.

Contributing TFs included CEBPB, ETS1, FOXO3, GATA1, GATA2, SPI1, STAT5A, and TAL1, linking these candidates to established hematopoietic regulatory networks [26–28].

## 3 Discussion

We examined how including INDELs changes the interpretation of regulatory variation at immune-associated GWAS loci. We combined K562 enhancer models with experimental benchmarks, functional annotation, and comparisons among linked variants. The results support evaluating INDELs alongside SNVs when selecting regulatory candidates. Earlier eQTL studies showed why this matters. Some SNV associations tag expression effects driven by linked INDELs [5]. Regulatory-QTL fine-mapping has also highlighted candidate INDELs at immune-disease loci [6]. Our analysis brings this principle to sequence-based prioritization by assessing the predicted effects of INDELs within their associated loci.

The MPRA results show how these predictions can guide experimental follow-up. Predictions correlated significantly with measured allelic effects (*P <* 10*^−^*^72^). Selecting the top 5% by absolute predicted effect increased direction concordance from 53.9% to 76.8%, making the predicted increase or decrease in activity more reliable. These variants also included a higher fraction of emVars, which showed experimentally detected activity differences between alleles. The benchmark used Siraj et al.’s subset of INDELs in elements classified as active in K562, based on reporter activity of at least one allele [8]. Within this experimentally defined setting, ranking helps identify which alleles to test first.

At GATA2, the predicted decrease in enhancer activity agrees with an established disease mechanism. Disruption of the +9.5 enhancer reduces GATA2 expression and is associated with GATA2 deficiency [19, 20]. The model’s recovery of this effect connects its prediction to a specific regulatory defect with existing experimental support.

INDELs and SNVs pointed to many of the same immune processes, as expected for candidates selected from immune-associated loci. The TF analyses suggest more specific differences within this shared biology. Among genome-wide top-ranked variants, FOXO3 and FUS binding regions showed greater enrichment for INDELs than for SNVs. TFs overlapping the most strongly separated lead-only INDELs were also associated with blood-cell development. One interpretation is that the two variant classes affect similar cellular functions through different patterns of TF binding-site overlap. This provides a starting point for testing which variants alter binding and which factors mediate their effects.

Edit length offers another way to interpret these predictions. Larger edits can affect several positions in a binding site or change the distance between regulatory sites, providing plausible explanations for stronger effects. Longer INDELs were more likely to be selected, but short edits still accounted for most candidates. Comparing variants of similar length can help separate these biological explanations from a model’s tendency to assign larger effects to larger edits.

Improving positional stability did not consistently improve biological performance, even though input shifts can affect CNN predictions [14, 29, 30]. Moderate consistency regularization improved deletion-effect direction recovery, while shift augmentation gave the largest immune- and blood-cancer INDEL enrichment estimates. We therefore selected shift augmentation for locus-level prioritization. These trade-offs support evaluating models for their intended use, since recovering effect direction and ranking regulatory candidates are distinct tasks.

The study’s scope also shapes its interpretation. A broader search around SNV-led associations could identify additional INDEL candidates beyond the recorded leads examined here. Experimental studies have shown that several linked variants can affect regulation at the same locus [7], so lead-only selection captures one useful pattern of regulatory variation. Testing in primary immune cells and expanding the longer-INDEL benchmarks would address the present reliance on K562 and short edits. The fixed Phase I encoder also limits how much training can correct positional sensitivity. Establishing disease causality will require combining functional predictions with genetic fine-mapping and experimental evidence.

Evaluating INDELs alongside SNVs gives a more complete view of gene regulation associated with complex diseases. These rankings can guide reporter assays and allele-specific perturbations, helping connect genetic associations to the sequence changes and regulatory mechanisms that underlie them.

## 4 Methods

### 4.1 K562 enhancer data and model architecture

Enhancer regions were defined as K562 DNase I–hypersensitive sites (DHSs) overlapping H3K27ac ChIP–seq peaks [11, 15, 31]. We excluded exonic regions, regions within 2 kb of a transcription start site, and ENCODE-blacklisted regions [32]. Negative controls were sampled at a 2:1 ratio from K562 open-chromatin regions that did not overlap enhancers or the ENCODE blacklist. Each 1-kb interval was expanded by 501 bp upstream and 500 bp downstream to generate a 2,001-bp GRCh38 (hg38) input sequence, which was one-hot encoded using channels for A, C, G, and T. Chromosomes 1–6, 10–22, X, and Y were used for training, chromosome 7 for validation, and chromosomes 8–9 for testing. The final training, validation, and test sets contained 13,915/27,383, 884/1,839, and 1,322/3,020 positive and control regions, respectively.

We used the pretrained TREDNetV2 Phase I model, based on the published TREDNet framework [11], as a fixed sequence encoder. Phase I maps each 2,001-bp input to 4,560 genomic and epigenomic prediction probabilities. Its weights were held fixed throughout this study. For each region, we precomputed Phase I representations at every integer displacement from *−*10 to +10 bp, producing an array of shape (*N*_regions_, 21, 4,560).

The Phase II enhancer classifier maps a 4,560-feature Phase I vector, reshaped to (4,560, 1), to a binary enhancer probability:

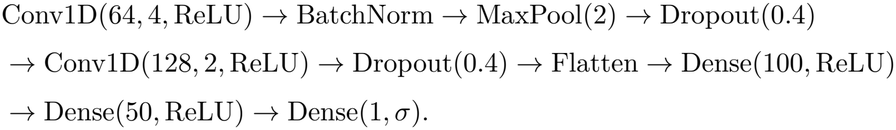

All Phase II models used Adadelta with a learning rate of 0.001, a batch size of 64, class weights *{*0 : 0.754, 1 : 1.484*}*, training seed 123, and early stopping with patience 15.

### 4.2 Shift-aware training strategies

We compared the pre-existing K562 TREDNetV2 Phase II checkpoint, derived from the published TREDNet framework [11], with models trained under three new Phase II strategies. Because Phase I was frozen, the training strategies differed only in how the precomputed shifted representations were used.

The TREDNetV2 retrain used the centered (shift = 0) Phase I representation and served as the baseline. For training-time shift augmentation, one displacement was sampled uniformly from *−*10 to +10 bp for each region at each epoch, and the corresponding Phase I representation was used for training. Consistency regularization instead presented *K* shifted representations of the same region and penalized disagreement among their Phase II logits, following transformation-based consistency regularization [33]:

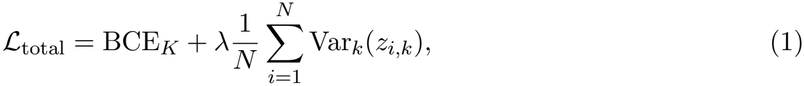

where BCE*_K_* is the class-weighted binary cross-entropy averaged over the *K* representations and *z_i,k_* is the Phase II logit for representation *k* of region *i*. Probabilities were clipped to [10*^−^*^7^, 1*−*10*^−^*^7^] before conversion to logits.

For each odd *K*, the shifted representations were consecutive integer displacements centered on zero,

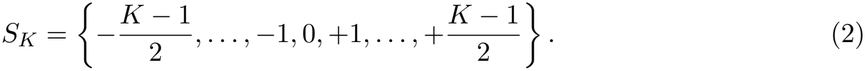

We evaluated *K ∈ {*3, 5, 7, 11*}* and *λ ∈ {*0, 1, 5, 10, 25*}*. All newly trained models used the Phase II architecture and optimization settings described above.

### 4.3 Model evaluation and variant-effect benchmarks

Positional sensitivity was evaluated on the held-out K562 test set using the precomputed Phase I representations at each nonzero integer displacement from *−*10 to +10 bp. For each region, we calculated the maximum absolute change in enhancer probability across shifts and summarized its mean and 95th percentile across regions. We also measured the fraction of regions crossing the validation-derived FPR10 classification threshold under at least one shift.

Predicted allelic effects for SNVs were evaluated using 38,474 K562 SuRE variants, comprising 19,237 significant SNVs and 19,237 matched controls [34]. Reference and alternate alleles were substituted at position 1000 of the 2,001-bp hg19 input, and the predicted allelic effect was defined as

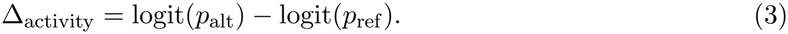

Pearson and Spearman correlations were calculated between signed predicted and experimental effects among significant SNVs. Direction concordance was evaluated after ranking variants by predicted-effect magnitude, *|*Δ_activity_*|*, whereas AUROC and AUPRC measured discrimination between significant variants and controls.

INDEL performance was evaluated using 751 1-bp deletions from 14 regulatory elements assayed across nine cell lines [35]. The benchmark contained 194 significant deletions, defined by *P <* 10*^−^*^5^ and *|*Δ_MPRA_*| ≥* 0.05, and 557 controls with *|*Δ_MPRA_*| <* 0.05. For each deletion, the shortened alternate allele was represented using both left- and right-aligned windows, and the predicted allelic effect was the mean of the two signed logit differences,

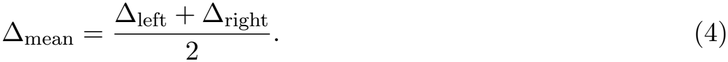

Pearson and Spearman correlations and direction concordance were calculated among the 194 significant deletions. Confidence intervals were estimated by regulatory-element-cluster bootstrap, and paired changes in direction calls between models were tested using exact McNemar tests.

### K562 MPRA benchmark of INDELs

We obtained variant annotations and K562 allelic effects from Supplementary Table 4 of Siraj et al. [8]. We identified 22,951 INDELs by requiring unequal reference and alternate allele lengths, then retained the 22,829 variants with finite K562 log_2_Skew estimates. Restricting the set to regulatory elements classified as active in K562 by the source study yielded 4,542 INDELs in MPRA-active elements. In the source study, an element was active when at least one allele had *|* log_2_ FC*| >* 1 and Bonferroni-adjusted *P <* 0.01 for reporter activity; variants in active elements were called emVars at allelic-effect FDR *<* 0.1 [8]. The retained set comprised 2,597 deletions and 1,945 insertions. This complete eligible set included 1,429 variants classified as emVars by the source study and 3,113 other variants in active elements. Reference alleles were verified against UCSC hg19/GRCh37, and all 4,542 variants passed sequence quality control and were scored by each model. After trimming shared allele padding, we constructed 2,001-bp reference and alternate sequences in left- and right-aligned views, with the second view displaced by the ALT-minus-REF length difference. The TREDNetV2 retrain, shift augmentation, and consistency (*K* = 5, *λ* = 1) models scored both views. Probabilities were clipped to [10*^−^*^6^, 1 *−* 10*^−^*^6^] before logit conversion, and signed ALT-minus-REF logit differences were averaged across views. Pearson and Spearman correlations with measured log_2_Skew and two-sided correlation *P* values were computed using SciPy. Direction concordance was the fraction of variants with matching predicted and measured effect signs. Pairwise model differences were assessed using 10,000 paired variant bootstrap resamples with Holm-adjusted two-sided *P* values. Direction calls were also compared using exact McNemar tests.

We summarized counts and correlations in length bins of 1, 2–5, 6–10, 11–20, and *>* 20 bp. Source annotations defined genomic-consequence classes in coding, UTR, intronic, then other non-coding precedence. For shift augmentation, variants were ranked globally by absolute predicted effect. Direction concordance was calculated in the full set and nested top 50%, 20%, 10%, and 5% subsets, then within each length bin and genomic annotation. We calculated Wilson 95% confidence intervals for direction concordance and summarized the source-study emVar fraction and mean absolute log_2_Skew within each ranked subset. The annotation groups comprised DHS, CRE, distal CRE (CRE outside promoters), promoter, and the complement of CRE overlap.

### 4.4 Genome-wide variant prioritization and functional annotation

Genome-wide analysis began with 36,685,086 common, non-exonic GRCh38 variants with minor-allele frequency *≥* 0.01, defined using the 2017 dbSNP resource [36]. GWAS annotations were obtained from the NHGRI–EBI GWAS Catalog [37]. Immune-associated variants were selected using Experimental Factor Ontology annotations [38] and expanded to include strong-LD proxies from the European (EUR) 1000 Genomes population [39]. The annotation set contained 95,158 immune-associated variants (85,708 SNVs and 9,450 INDELs), including 21,227 blood-cancer-associated variants (19,153 SNVs and 2,074 INDELs). We retained all 1,592,084 GWAS-annotated SNVs and INDELs and sampled, without replacement, 1,000,000 non-GWAS SNVs and 500,000 non-GWAS INDELs using seed 42, yielding 3,092,084 variants for scoring.

Each variant was evaluated with the TREDNetV2 retrain, the shift augmentation model, and the consistency model (*K* = 5, *λ* = 1). The first variant base was placed at model index 1000, with the allele-specific right flank trimmed or extended to maintain a 2,001-bp input. Predicted allelic effects were defined as

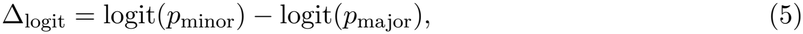

and variants were ranked separately within each model and variant class by |Δ_logit_|.

GWAS enrichment measured whether annotations were more frequent in the top-ranked set than in the remaining variants, after accounting for sampling. We evaluated any-GWAS, immune-associated, and blood-cancer-GWAS annotations from the NHGRI–EBI GWAS Catalog [40]. Sampling weights represented the full variant universe: 31,567,436*/*1,000,000 for non-GWAS SNVs, 3,525,566*/*500,000 for non-GWAS INDELs, and 1 for GWAS variants. The weighted top 10% served as the primary ranking threshold. The top 5% and 20% were evaluated in sensitivity analyses. Weighted odds ratios and 95% confidence intervals were estimated from 5,000 paired, chromosome-stratified, 5-Mb block-bootstrap replicates. At the primary cutoff, 12 paired contrasts compared the shift augmentation and consistency models with the TREDNetV2 retrain across two variant classes and three GWAS categories. The resulting *P* values were corrected using the Benjamini–Hochberg procedure.

Subsequent annotation and locus-prioritization analyses used predicted allelic effects from the shift augmentation model. K562 transcription factor overlap was assigned using ReMap2022 peaks [22]. Within each variant class, enrichment of individual TFs among top-ranked immune-associated variants was tested against the remaining variants using Fisher exact tests with Benjamini–Hochberg correction. Class-specific odds ratios were also compared descriptively. For each of the three categories (all scored, GWAS-annotated, and immune-associated variants), we ranked SNVs and INDELs separately by absolute predicted effect and used two-sided Welch t-tests to compare mean TF counts in the top 10% with those in the remaining 90%. We applied Benjamini–Hochberg correction across these six tests. We corrected separately for eight Welch tests comparing GWAS variants with non-GWAS variants and immune-associated GWAS variants with other GWAS variants. These tests covered both variant classes and both the full and top-ranked sets. The figure brackets show the comparisons for the top-ranked sets.

For locus-level prioritization, we considered non-promoter, non-exonic LD blocks defined by *r*^2^ *>* 0.8, using PLINK with the EUR population of the 1000 Genomes Project [39, 41]. We required the recorded lead to be an immune-associated INDEL and all LD proxies to be resolved and scored. Sampling-weighted SNV and INDEL predicted-effect-magnitude distributions were pooled, and their weighted 90th percentile defined the pooled top-10% threshold, *T*_pool_ = 0.1483. For each variant *j* in a block, the threshold ratio was

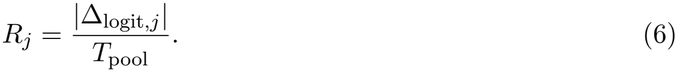

Blocks were classified according to which variants met or exceeded *R* = 1. Lead-only blocks required *R*_lead_ *≥* 1 and *R_j_ <* 1 for every LD proxy. Lead–proxy separation was defined as

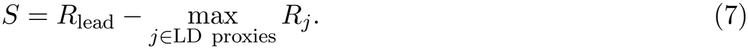

For a threshold-independent comparison, we also used the raw logit-scale separation *D* = *|*Δ_logit,lead_*| −* max*_j_ |*Δ_logit*,j*_*|*. A positive *D* means that the lead has the largest predicted-effect magnitude in its block. INDEL length was the absolute difference between reference- and alternate-allele lengths. We summarized insertions and deletions separately in prespecified bins of 1, 2–5, 6–10, 11–20, and *>* 20 bp. Confidence intervals for binned rates and medians used 1,200 resamples of chromosome-specific 5-Mb genomic windows. A logistic model with log(1 + length), edit type, proxy count, and INDEL-proxy fraction estimated the adjusted length and edit-type associations with lead-only status.

For LD robustness, we generated 10,000 independent-draw null replicates using the survey-weighted empirical SNV and INDEL score distributions while holding each block’s proxy number and variant-class composition fixed. We repeated the same block analysis with the TREDNetV2 retrain, constructed an identically eligible SNV-led cohort, and recalculated pooled thresholds at the top 5%, 10%, and 20%.

We analyzed the 400 lead-only INDELs and 3,130 lead-only SNVs from the immune-associated LD blocks selected using the same eligibility criteria using rGREAT v2.10.0 [23, 24]. Both hg38 BED sets were processed with the same GO Biological Process and hg38 gene annotations (GO.db, org.Hs.eg.db, and the hg38 knownGene TxDb, all version 3.21.0), basal-plus-extension domains (5 kb upstream, 1 kb downstream, 1 Mb maximum extension), and a genomic background excluding assembly gaps. The archived GREAT v4.0.4 exports used different gene and ontology annotations and curated regulatory domains. These were not combined with the rGREAT results. Within each cohort, leading terms were ranked by adjusted genome-background binomial *P* value after requiring 10–600 annotated genes, at least 10 assigned regions, and adjusted *P <* 0.05. GO ancestors and descendants were removed greedily to display eight nonredundant terms. Region coverage for the two cohorts was compared by two-sided Fisher exact tests across the union of 5,424 observed GO terms, with Benjamini–Hochberg correction. Plotted INDEL-to-SNV coverage risk ratios have 95% log-Wald confidence intervals.

For the 50 lead-only variants of each class with the greatest lead–proxy separation *S*, we collected TFs whose K562 ReMap peaks overlapped the lead variant [22]. We tested the unique overlapping TFs for GO Biological Process enrichment using g:Profiler, a common custom background of 399 TF names observed across the eligible LD-block leads, and g:SCS correction [25]. Of the 190 SNV TF names submitted, 188 mapped in g:Profiler. All 99 INDEL TF names mapped. Direct INDEL–SNV TF-term contrasts used two-sided Fisher tests and Benjamini–Hochberg correction across 2,552 terms present in both g:Profiler outputs.

### 4.5 Regulatory-INDEL case studies

Two previously characterized regulatory loci were used for a focused evaluation of the shift augmentation model. The SMIM1 analysis compared the 3-bp insertion rs143702418 with a matched 3-bp insertion rs3084408 using GRCh37 coordinates, experimental effects from the K562 MPRA benchmark, and published functional annotations [8, 17]. The comparator was matched on intron, CRE, distal CRE, DHS, and promoter annotations and selected from non-emVars with approximate 90% MPRA confidence intervals contained within *±*0.25 log_2_ Skew. The GATA2 analysis compared the causal 28-bp deletion rs1553770655 with the nearby likely-benign deletion rs1462800083 using GRCh38 coordinates and published functional and ClinVar annotations [19–21].

For the SMIM1 alleles, two 2,001-bp sequence views were constructed using the left- and right-flank alignments described above. For the GATA2 alleles, two 2,001-bp windows were constructed with the first affected base positioned at model index 1000 or 1001. Predicted allelic effects on the logit scale were calculated as above and averaged across the two views or windows,

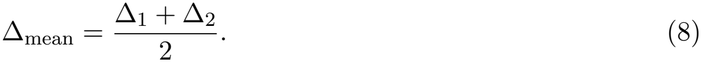

Predicted-effect magnitudes, *|*Δ_mean_*|*, were used for ranking. SMIM1 percentiles were calculated relative to the shift augmentation distributions for the 4,541 other K562-active benchmark INDELs and, separately, 140 other 3-bp insertions. GATA2 percentiles were calculated relative to the second-pass distributions from the shift augmentation model for 9,450 immune-associated INDELs and, separately, 58 immune-associated deletions of 20–40 bp. Empirical background-tail *P* values were the fractions of absolute background effects greater than or equal to each absolute case effect, including ties. Each SMIM1 benchmark allele was excluded from its own background when calculating its empirical tail.

### 4.6 Software

Model training used Python 3.13, TensorFlow 2.20.0, Keras 3.14.1, and NumPy 2.4.6. Downstream analyses used SciPy 1.17.1, scikit-learn 1.9.0, pandas 3.0.3, h5py 3.14.0, and pybedtools 0.12.0. LD proxy of GWAS variants use Plink on the 1000 Genome EUR population.

The authors used generative AI to assist with Python scripting and proofreading. The authors directed the study design, methodological choices, data analysis, and scientific interpretation. They reviewed and verified the scientific content.

## Data availability

The baseline architecture follows the published TREDNet framework [11].

Raw SuRE sequencing data are available under GEO accession GSE128325, and the processed SNV-level data are available through the accompanying OSF repository [34]. Kircher deletion data accompany the original study [35]. K562 MPRA variant annotations and allelic effects were obtained from Supplementary Table 4 of Siraj et al. [8].

GWAS annotations were obtained from the NHGRI–EBI GWAS Catalog [40]. K562 TF-peak annotations were obtained from ReMap2022 [22]. Gene-set enrichment used g:Profiler [25].

Code developed for this study for model training and evaluation, variant scoring, GWAS analyses, and manuscript-figure generation is available under the MIT License at https://github.com/ NLM-DIR/Shift-Aware-TREDNetV2.

## Acknowledgements

This research work was supported, in part, by the National Center for Biotechnology Information of the National Library of Medicine (NLM), National Institutes of Health (NIH). The contributions of the NIH author(s) are considered Works of the United States Government. The findings and conclusions presented in this paper are those of the author(s) and do not necessarily reflect the views of the NIH or the U.S. Department of Health and Human Services.

## Author contributions

I.O. conceived the initial research direction. V.C., D.H., and I.O. jointly designed the study. V.C. and D.H. developed the computational methodology, with D.H. contributing technical guidance, model evaluation, troubleshooting, and interpretation of results. I.O. guided the linkage-disequilibrium analyses, biological interpretation, and overall scientific framing of the study. V.C. implemented the computational methods, trained and evaluated the models, conducted MPRA benchmarking, genome-wide variant prioritization, and downstream analyses, and prepared all figures and tables. V.C. drafted the manuscript. D.H. and I.O. provided ongoing scientific guidance and critically reviewed and revised the manuscript. I.O. supervised the research. All authors reviewed and approved the final manuscript.

## Additional Information

### Correspondence

Correspondence and requests for materials should be addressed to Ivan Ovcharenko.

