## Supplementary Information for "Regulatory INDEL Prioritization in SNV-Dominated Immune-Associated GWAS Loci"

*Corresponding author: Ivan Ovcharenko (ovcharen@nih.gov).

### Supplementary Results:
### Detailed positional-sensitivity analyses and Phase II model sweep

To characterize TREDNetV2 positional sensitivity in greater detail, we evaluated the 4,342 held-out regions at every integer shift from $-10$ to $+10$ bp. At $\pm 1$ bp, the mean absolute enhancer-probability change was 0.010. It increased to 0.015 at $\pm 10$ bp, with slightly larger changes for enhancers than controls (0.016 versus 0.014). Across the 20 nonzero shifts, the median per-region maximum absolute change was 0.021, and the 95th percentile was 0.078. Under a 10-bp displacement, 4.61% of enhancers and 1.82% of controls crossed the fixed FPR10 classification threshold in at least one direction (Figure S1a).

We trained the TREDNetV2 retrain using only centered Phase I prediction vectors to separate the effect of retraining from that of shift-aware training. The TREDNetV2 retrain achieved an AUROC of 0.888 and an AUPRC of 0.804, compared with 0.889 and 0.807, respectively, for TREDNetV2. The mean maximum enhancer-probability change was 0.030 for the TREDNetV2 retrain and 0.028 for TREDNetV2. The corresponding proportions of regions crossing the classification threshold under at least one shift were 4.08% and 4.63% (Figure S1c). These similarities supported using the TREDNetV2 retrain as the centered-input baseline.

The Phase II training set varied both the number of shifted representations, $K$, and the consistency-penalty strength, $\lambda$. Shift augmentation closely matched the TREDNetV2 retrain in classification performance and positional sensitivity. Increasing the consistency penalty progressively reduced prediction changes across shifted inputs, but stronger penalties also reduced AUROC and AUPRC (Figure 2e; Figure S1b; Table S1). For the moderate consistency model ($K = 5$, $\lambda = 1$), the 95th-percentile maximum shift-dependent enhancer-probability change decreased from 0.084 to 0.079, while the AUPRC was 0.808. Stronger regularization compressed the model's enhancer-probability distributions by moving enhancer probabilities downward and control probabilities upward (Figure S1d). The proportion of regions crossing the classification threshold nevertheless remained near 4% across representative models, illustrating that continuous positional stability and threshold-based classification stability are distinct properties.

Supplementary Table S1: **Classification performance and positional sensitivity for representative Phase II training strategies.** AUROC and trapezoidal AUPRC were computed on 4,342 held-out test regions. The p95 metric is the 95th percentile of each region's maximum absolute enhancer-probability change across 20 nonzero shifts. FPR10 entries give marginal Wilson 95% confidence intervals.

| Model | AUROC | AUPRC | p95 $\lvert\Delta p\rvert$ | FPR10 flips, % (95% CI) |
| --- | --- | --- | --- | --- |
| TREDNetV2 retrain | 0.888 | 0.804 | 0.084 | 4.08 (3.53–4.71) |
| Shift augmentation | 0.888 | 0.804 | 0.084 | 4.17 (3.61–4.80) |
| Consistency ($K = 5$, $\lambda = 1$) | 0.889 | 0.808 | 0.079 | 4.21 (3.66–4.85) |
| Consistency ($K = 5$, $\lambda = 5$) | 0.882 | 0.796 | 0.065 | 4.33 (3.76–4.98) |
| Consistency ($K = 11$, $\lambda = 25$) | 0.872 | 0.778 | 0.040 | 4.03 (3.48–4.66) |

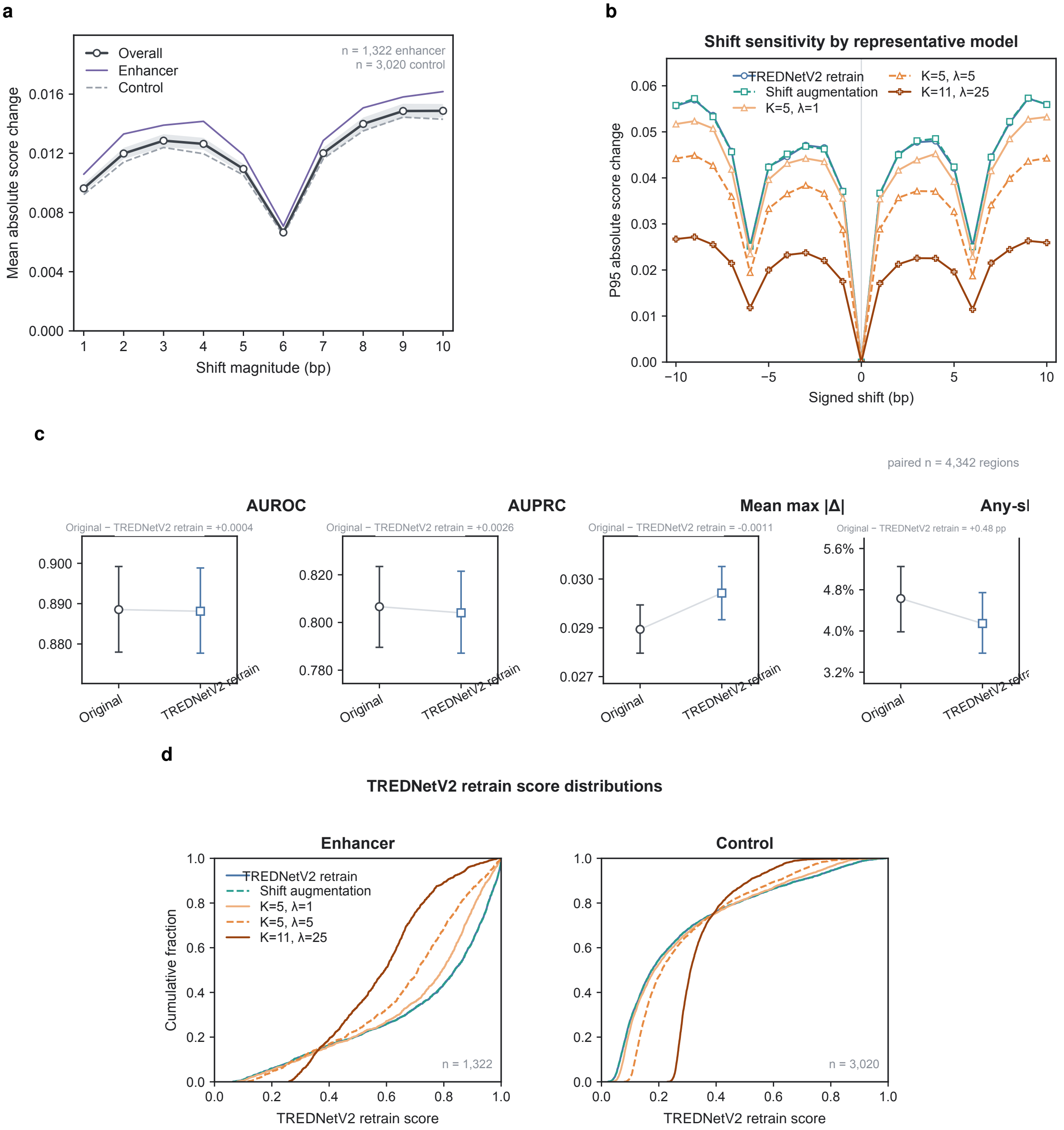


Supplementary Figure S1. **Detailed positional-sensitivity and Phase II training analyses.** **a)** Mean absolute enhancer-probability change at shift magnitudes of 1–10 bp, averaged across paired leftward and rightward displacements. Shading denotes the 95% region-bootstrap interval for the overall mean. **b)** Shift-specific 95th-percentile absolute enhancer-probability change across displacements from $-10$ to $+10$ bp for representative models. **c)** AUROC, AUPRC, mean maximum enhancer-probability change, and FPR10 flip rate for TREDNetV2 and the TREDNetV2 retrain. Error bars denote paired, label-stratified 95% bootstrap intervals. **d)** Cumulative distributions of centered enhancer probabilities for 1,322 enhancers and 3,020 controls under representative consistency penalties.

### Supplementary Results: Saturation-mutagenesis deletion benchmark

We evaluated 751 enhancer 1-bp deletions from the Kircher saturation-mutagenesis dataset [1], including 194 deletions with significant experimental effects ($P < 10^{-5}$; $|\Delta_{\mathrm{MPRA}}| \geq 0.05$) and 557 controls across 14 regulatory elements and nine cell lines. Following Korsakova et al. [2], each deletion was evaluated using left- and right-aligned representations, and the logit-scale effects were averaged:

$$\Delta_{\mathrm{mean}} = \frac{\Delta_{\mathrm{left}} + \Delta_{\mathrm{right}}}{2}.$$

All 194 significant deletions were included in the direction-concordance analysis. The 74 zero-effect controls were excluded from this endpoint.

With left/right averaging, the consistency model ($K = 5$, $\lambda = 1$) achieved 79.90% direction concordance, compared with 76.29% for the TREDNetV2 retrain and 75.77% for the shift augmentation model. Relative to the TREDNetV2 retrain and the shift augmentation model, respectively, it corrected direction calls for seven and eight deletions without changing any previously correct calls. Exact two-sided McNemar tests gave $P = 0.016$ and $P = 0.008$, respectively. Both comparisons had a BH-adjusted $q$ value of 0.031 (Supplementary Figure S2a; Supplementary Table S2). The advantage was already present under single-pass inference and remained after alignment averaging, indicating that consistency training and inference-stage averaging provide complementary corrections. Paired bootstrap estimates of the model differences are provided in Supplementary Figure S2 b.

The improvement was specific to effect direction. Moderate consistency reduced median left/right disagreement to 0.054, compared with 0.076 for the shift augmentation model and 0.080 for the TREDNetV2 retrain. After averaging, however, its Pearson correlation with experimental effects ($r = 0.453$) was lower than those of the TREDNetV2 retrain ($r = 0.473$) and the shift augmentation model ($r = 0.471$). Spearman correlations remained similar. Stronger regularization further reduced alignment disagreement without improving direction recovery. Thus, moderate consistency regularization was preferable for recovering whether a deletion increased or decreased activity, whereas the TREDNetV2 retrain and the shift augmentation model better preserved the continuous relationship between predicted and measured effects.

To test whether direction recovery persisted for a larger computational perturbation, we rescored each benchmark site as a 10-bp deletion beginning at the experimentally deleted nucleotide while retaining the measured 1-bp effect as the reference (Supplementary Table S3). Direction concordance decreased to 65.46 to 67.01% across models, with no detectable pairwise differences among their 10-bp direction calls (all exact McNemar $P \geq 0.25$), indicating that the consistency model's advantage did not extend to this length-mismatched comparison.

Supplementary Table S2: **Single-pass and left/right-averaged inference on 194 significant Kircher deletions.** Each paired entry is reported as single pass / left/right average. Median disagreement is median $|\Delta_L - \Delta_R|$ and does not depend on which single alignment is designated for the single-pass comparison.

| Model | Pearson $r$ | Spearman $\rho$ | DCR (%) | Median $\lvert\Delta_L - \Delta_R\rvert$ |
| --- | --- | --- | --- | --- |
| TREDNetV2 retrain | 0.492 / 0.473 | 0.577 / 0.579 | 73.71 / 76.29 | 0.080 |
| Shift augmentation | 0.490 / 0.471 | 0.578 / 0.576 | 74.23 / 75.77 | 0.076 |
| Consistency ($K = 5$, $\lambda = 1$) | 0.463 / 0.453 | 0.580 / 0.573 | 78.35 / 79.90 | 0.054 |
| Consistency ($K = 5$, $\lambda = 5$) | 0.451 / 0.431 | 0.587 / 0.571 | 75.77 / 78.87 | 0.041 |
| Consistency ($K = 11$, $\lambda = 25$) | 0.403 / 0.382 | 0.584 / 0.566 | 75.77 / 79.90 | 0.027 |

Supplementary Table S3: **Direction concordance for 1-bp and 10-bp computational deletions compared with the same 194 significant experimental 1-bp deletions.** The 10-bp deletion began at the experimentally deleted nucleotide, and predicted effects used left/right-averaged inference.

| Model | 1-bp DCR (%) | 10-bp DCR (%) | Change (percentage points) |
| --- | --- | --- | --- |
| TREDNetV2 retrain | 76.29 | 66.49 | −9.79 |
| Shift augmentation | 75.77 | 67.01 | −8.76 |
| Consistency ($K = 5$, $\lambda = 1$) | 79.90 | 65.46 | −14.43 |

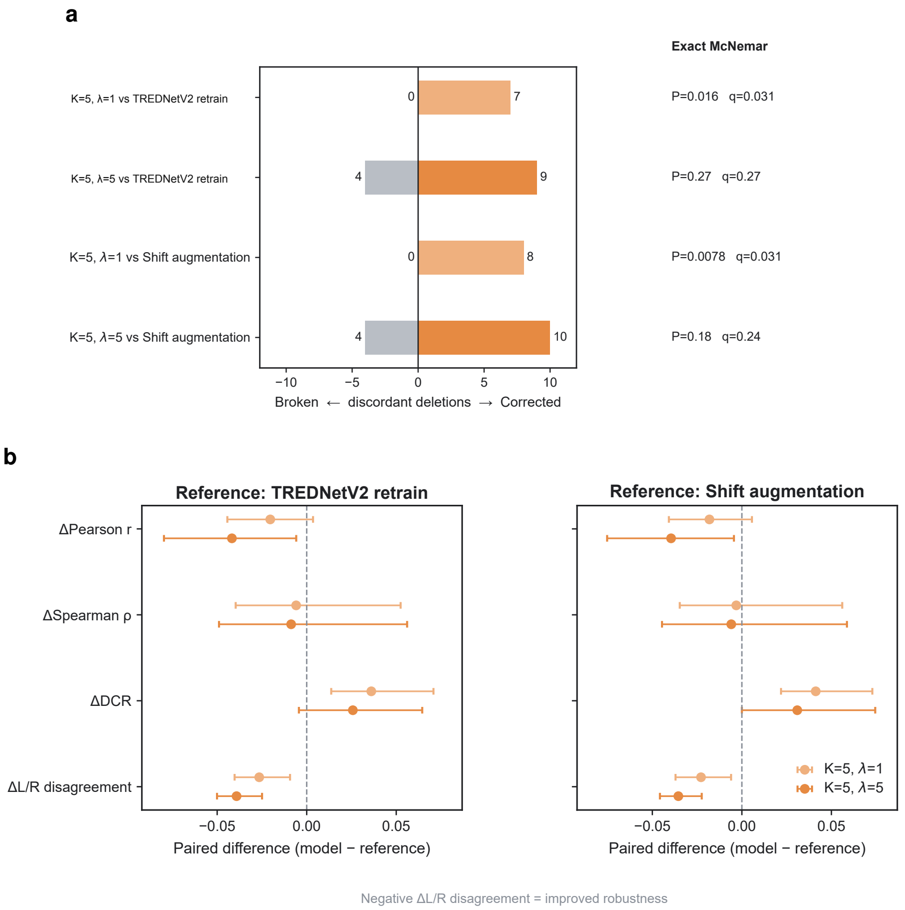



Supplementary Figure S2. **Direction recovery and paired model comparisons for Kircher deletions.** **a)** Numbers of direction calls corrected or broken by consistency regularization relative to the TREDNetV2 retrain and Shift augmentation among 194 deletions with significant experimental effects. Predictions use left/right-averaged logit-scale effects. Consistency ($K = 5$, $\lambda = 1$) corrected seven and eight calls, respectively, without changing any previously correct calls. $P$ values are from exact two-sided McNemar tests. The $q$ values use Benjamini–Hochberg correction across four comparisons. **b)** Paired differences between consistency models and the TREDNetV2 retrain or Shift augmentation on the same 194 deletions. Error bars denote 95% intervals from 5,000 paired regulatory-element-cluster bootstrap replicates.

#### Supplementary Results: K562 SuRE SNV controls

Because SNVs do not displace surrounding sequence, the K562 SuRE benchmark served as a negative control for shift-specific training effects [3]. We compared the predicted log-odds difference, $\Delta_{\text{activity}} = \text{logit}(p_{\text{alt}}) - \text{logit}(p_{\text{ref}})$, with the measured reporter-assay difference. Among 19,237 significant SNVs, the TREDNetV2 retrain, shift augmentation, and moderate consistency regularization ($K = 5$, $\lambda = 1$) produced similar Pearson correlations ($r = 0.149$, 0.150, and 0.143), Spearman correlations ($\rho = 0.317$, 0.317, and 0.312), and top-5% direction concordance (87.06 to 87.73%). Thus, the principal shift-aware strategies largely preserved SNV effect prediction (Supplementary Figure S3a–c; Supplementary Table S4). Results across additional ranking thresholds are shown in Supplementary Figure S3 d.

Supplementary Table S4: **K562 SuRE benchmark results using logit-scale $\Delta_{\text{activity}}$.** $r_P$ and $r_S$ are Pearson and Spearman correlations between $\Delta_{\text{activity}}$ and $\Delta_{\text{MPRA}}$ among the 19,237 SuRE-significant SNVs. $\text{DCR}_{5\%}$ is the direction concordance rate among the top 5% of all 38,474 variants ranked by $|\Delta_{\text{activity}}|$ ($N = 1{,}924$).

| Model | $r_P$ | $r_S$ | $\text{DCR}_{5\%}$ (%) |
| --- | --- | --- | --- |
| TREDNetV2 retrain | 0.149 | 0.317 | 87.16 |
| Shift augmentation | 0.150 | 0.317 | 87.06 |
| Consistency ($K = 5$, $\lambda = 1$) | 0.143 | 0.312 | 87.73 |
| Consistency ($K = 5$, $\lambda = 5$) | 0.134 | 0.300 | 85.97 |
| Consistency ($K = 11$, $\lambda = 25$) | 0.123 | 0.290 | 82.90 |

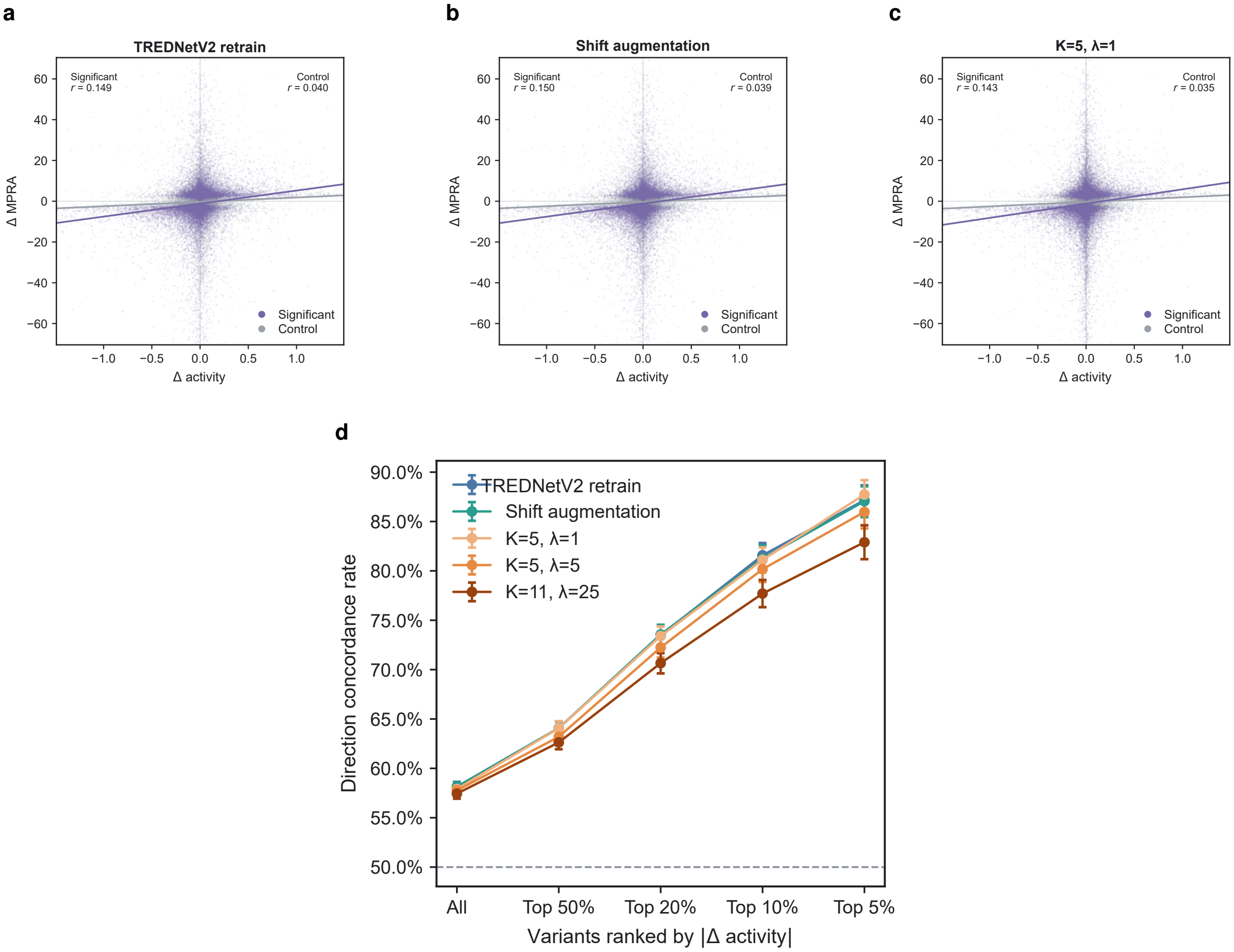


Supplementary Figure S3. **K562 SuRE SNV effect prediction and direction concordance.** **a–c)** Predicted logit-scale $\Delta_{\text{activity}}$ compared with measured reporter-assay effects for the TREDNetV2 retrain, Shift augmentation, and Consistency ($K = 5$, $\lambda = 1$). Each panel includes 19,237 SuRE-significant SNVs and 19,237 matched controls. Lines show linear fits, and Pearson correlations are shown separately for each group. **d)** Direction concordance after ranking all 38,474 SuRE variants by absolute predicted-effect magnitude. Error bars denote 95% paired-bootstrap intervals.

#### Supplementary Results: LD-block calibration and candidate composition

The observed 400 lead-only INDEL blocks fell within the independent-draw null distribution (mean 413.7, 95% interval 376 to 453; one-sided empirical $P = 0.768$; Figure S4a). The null preserves block size and proxy class, but does not reproduce within-block score correlation. The TREDNetV2 retrain identified 397 lead-only blocks and shift augmentation identified 400. The models shared 387 candidates (Jaccard 0.944; paired exact $P = 0.678$). Under symmetric ascertainment, 3,130 of 52,074 SNV-led blocks (6.01%) and 400 of 6,472 INDEL-led blocks (6.18%) were lead-only. The adjusted INDEL-versus-SNV odds ratio was 1.003 (95% CI, 0.900 to 1.118; $P = 0.958$; Table S5). At pooled top-score cutoffs of 5%, 10%, and 20%, the corresponding INDEL-led lead-only counts were 265, 400, and 588 (Figure S4b). Thus, the 400-block set is a reproducible candidate list, but its size is not an enrichment result and does not distinguish shift augmentation from the TREDNetV2 retrain.

Of the 400 lead-only blocks, 374 contained only SNV proxies and 26 contained another INDEL (Table S6). The 374 all-SNV-proxy blocks comprised 131 one-base, 161 2–5-bp, 41 6–10-bp, 27 11–20-bp, and $14 > 20$-bp INDEL leads. These are candidates an SNV-only functional-scoring workflow would not evaluate.

The historical GREAT contrast compared 400 lead-only INDELs with 144 SNVs selected under a different rule. Those exports were not combined with the new GREAT reannotation. In the symmetric 400-versus-3,130 GREAT comparison, the independently ranked leading GO programs were identical. Seven sparse terms passed correction in the full unpaired direct scan: five assigned 5/400 INDELs and no SNVs, and two assigned no INDELs and 93–100/3,130 SNVs. The separate 400-versus-400 matched gene-context GO sensitivity analysis found no corrected term difference across 1,000 resamples. Thus, the shared leading programs provide a more stable summary than the sparse direct contrasts.

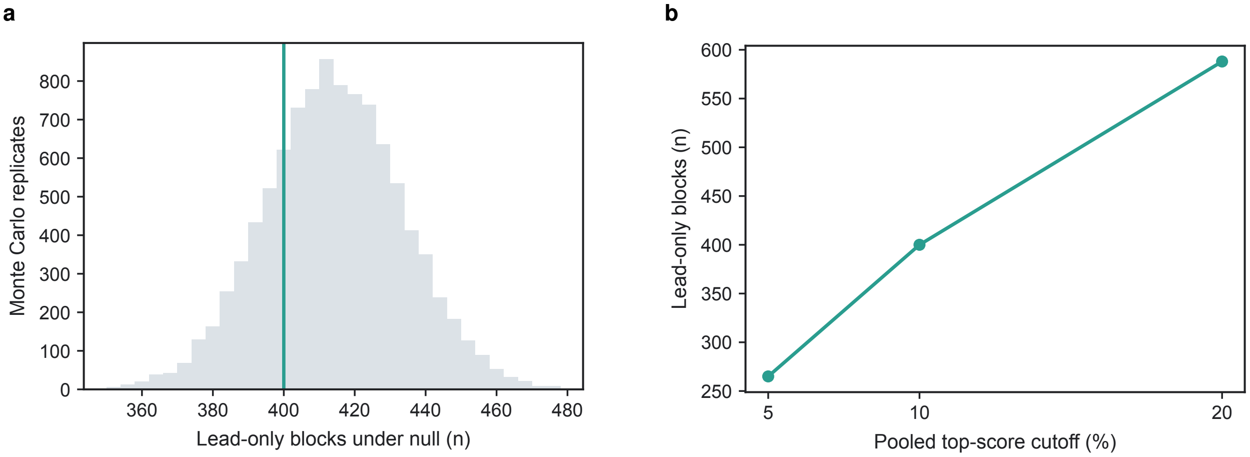


Supplementary Figure S4. **LD-block robustness.** **a)** Ten thousand independent-draw null replicates preserving each block's proxy count and SNV/INDEL composition. The vertical line marks 400 observed lead-only blocks. **b)** Lead-only candidate counts after recalculating survey-weighted pooled thresholds at the top 5%, 10%, and 20%. Counts describe model-based candidates, not confirmed causal variants.

Supplementary Table S5: **Symmetric lead-class comparison using identical eligibility criteria and the lead-only rule.** Confidence intervals are Wilson 95% intervals. The adjusted INDEL-versus-SNV odds ratio was 1.003 (95% CI, 0.900 to 1.118; $P = 0.958$).

| Lead class | Eligible blocks | Lead-only blocks | Lead-only rate, % | 95% CI, % |
| --- | ---: | ---: | :---: | :---: |
| SNV | 52,074 | 3,130 | 6.01 | 5.81 to 6.22 |
| INDEL | 6,472 | 400 | 6.18 | 5.62 to 6.79 |

Supplementary Table S6: **LD-proxy composition of the 400 lead-only INDEL-led blocks.** Blocks with exclusively SNV proxies contain lead INDEL candidates that would be absent from an SNV-only functional-scoring workflow.

| LD-proxy composition | Blocks, $n$ | Percentage of lead-only blocks |
| --- | ---: | ---: |
| SNV proxies only | 374 | 93.5% |
| Includes an INDEL proxy | 26 | 6.5% |
